# Digital Dissection: An Interactive Web Tool for Spatial Transcriptomics Analysis

**DOI:** 10.64898/2026.12.02.770955

**Authors:** Mingxin Liu, Huy Le, Lauren Chiu, Sriya Yalamanchili, Benjamin Ahn, Ece D Gamsiz Uzun, Alper Uzun

## Abstract

Spatial transcriptomics resolves gene expression across tissue sections, but interpreting a section requires several separate analytical tools and knowledge of R or Python. We present Digital Dissection, a browser-based tool that processes 10x Visium datasets and supports analysis from raw counts to candidate compounds in a single interface. In addition to quality control, clustering, and cell-type deconvolution, Digital Dissection supports freehand tissue region selection, differential expression analysis, pathway enrichment, and protein–protein interaction network analysis. The platform also identifies compound annotations associated with network hub proteins and provides an optional large language model interface for further biological exploration. We demonstrated the capabilities of Digital Dissection using spatial transcriptomics data from patients with prostate adenocarcinoma, lung adenocarcinoma, and glioblastoma. An integrated workflow that produced results comparable to those obtained through manual analysis in R. Digital Dissection is freely available at https://github.com/alperuzun/Digital-Dissection.

## Introduction

Spatial transcriptomics technologies profile gene expression at defined positions within tissue sections, allowing transcriptional patterns to be examined in relation to tissue architecture^1^. Interpreting these data typically requires several computational steps, including quality control (QC), clustering, and cell-type deconvolution. Although established R and Python packages support these analyses, combining methods across packages can require additional programming, data conversion, and manual coordination of intermediate outputs^2–4^. This complicates the application of multiple analytical methods to the same tissue regions, particularly for researchers without programming expertise.

Several interactive platforms have been developed for spatial transcriptomics analysis, although the range of methods available within each interface varies. Samui^5^ supports fast tissue image browsing and annotation; semla^6^ builds on Seurat^7^, an R toolkit for single-cell transcriptomics analysis, with interactive annotation and spatially aware analyses; spatialLIBD^8^ visualizes expression and clustering across tissue sections; spatialGE^9^ supports QC, domain detection, and differential expression; SpatialView^10^ enables comparisons across samples; and VST-DAVis^11^ integrates clustering, enrichment, and cell communication analyses for Visium HD. Although these platforms address many stages of spatial transcriptomics analysis, fewer combine user-defined tissue region comparisons, cell-type deconvolution, and downstream protein–protein interaction (PPI) network analysis within a single interface (Supplementary Table 1). Connecting regional expression differences to candidate gene targets and drug annotations can therefore require additional analytical tools.

To address these limitations, we developed Digital Dissection, a browser-based tool that integrates spatial transcriptomics analysis from preprocessing and clustering to interactive region selection, cell-type deconvolution, and downstream functional interpretation (Fig. 1). Users can cluster spots with Seurat based on gene expression alone or with BANKSY^12^ to incorporate spatial context, allowing tissue organization to be analyzed under different clustering approaches. Digital Dissection implements CARD^13^ for cell-type deconvolution and accepts either single-cell references or curated marker gene panels through CARDfree when a suitable reference is unavailable. Users can define regions of interest (ROIs) by drawing directly on the tissue image using a desktop computer or tablet and compare their expression profiles with other regions or the remainder of the section. Digital Dissection uses Proteinarium^14–17^ to construct and compare PPI networks across tissue regions and identifies hub proteins that can be matched to compounds in the Broad Institute Drug Repurposing Hub^18^. An optional large language model interface receives structured summaries of the selected tissue regions and supports biological interpretation by suggesting cell-type identities^19^, potential QC issues, and subsequent analyses. Digital Dissection uses a modular Docker architecture in which users select the analysis methods included in each deployment. Core computational analyses run locally within the Docker environment, while the optional language model interface communicates with the OpenAI^20^, Anthropic^21^, and Google Gemini^22^ application programming interfaces (APIs). We applied Digital Dissection to four publicly available tissue sections representing prostate adenocarcinoma, lung cancer, and glioblastoma, using different combinations of methods to investigate spatial heterogeneity. We also compared computational outputs with equivalent manual analyses in R to assess their concordance. These applications illustrate how Digital Dissection can characterize regional transcriptional differences and identify enriched biological pathways for further investigation.

**Fig. 1.**
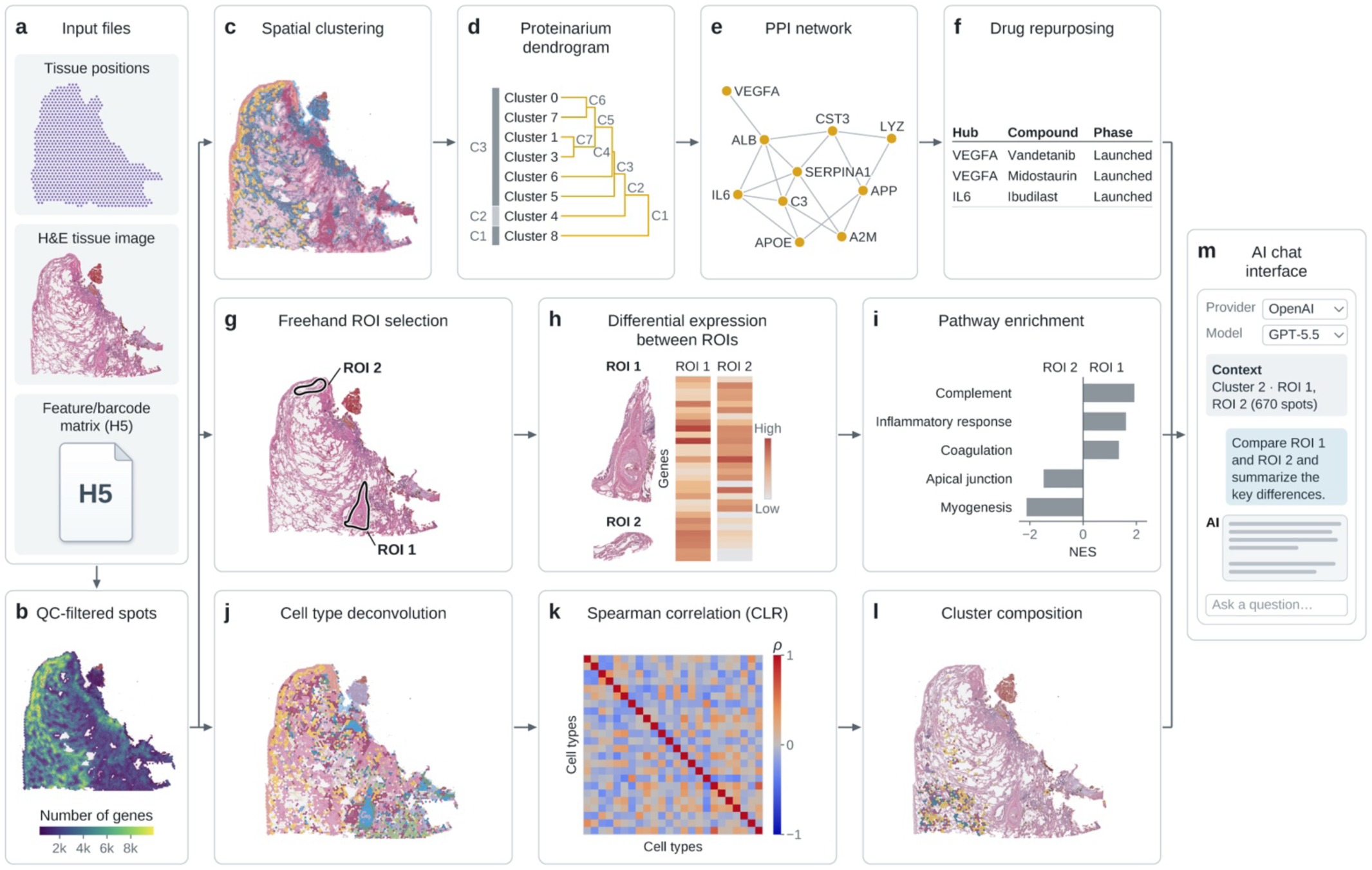
Overview of the Digital Dissection workflow. **a**, Input files, including the hematoxylin and eosin (H&E) tissue image. **b,** Quality control (QC) map showing the number of detected genes per spot after filtering. **c,** Seurat cluster assignments displayed on the tissue image. **d,** Proteinarium dendrogram showing relationships among cluster-level protein–protein interaction (PPI) networks. **e,** Proteinarium-based PPI network for a selected dendrogram group. **f,** Drug targets for hub proteins queried from the Broad Institute Drug Repurposing Hub. **g,** Two freehand regions of interest (ROIs) selected on the H&E image. **h,** Heatmap of the most variable genes across the two ROIs, shown next to the histology of each ROI. **i,** Enrichment of MSigDB Hallmark gene sets between the two ROIs, shown as normalized enrichment scores (NES). **j,** CARD deconvolution showing the dominant inferred cell type per spot. **k,** Spearman correlation between cell types calculated from centered log ratio (CLR)-transformed deconvolution proportions. **l,** Cell-type composition of spots from a selected cluster. **m,** Artificial intelligence (AI)-assisted chat interface. Clusters and ROIs can each serve as comparison groups for differential expression and Proteinarium. All panels are representative.

## Results

### Applications to human cancer tissue sections

We applied Digital Dissection to four publicly available 10x Visium tissue sections representing glioblastoma^23^, prostate acinar adenocarcinoma^24^, and lung cancer^25,26^. Across the four sections, we investigated differences in inferred PPI networks among glioblastoma transcriptional clusters, relationships between cell-type distributions and molecular profile in prostate cancer, transcriptional variation within a lung adenocarcinoma cluster, and signaling pathways potentially relevant to immunotherapy nonresponse. For all tissue sections, we also compared selected computational outputs with manually executed analyses using matching parameters. Representative outputs from each analysis method, generated from the lung adenocarcinoma section, are shown in Fig. 2.

**Fig. 2.**
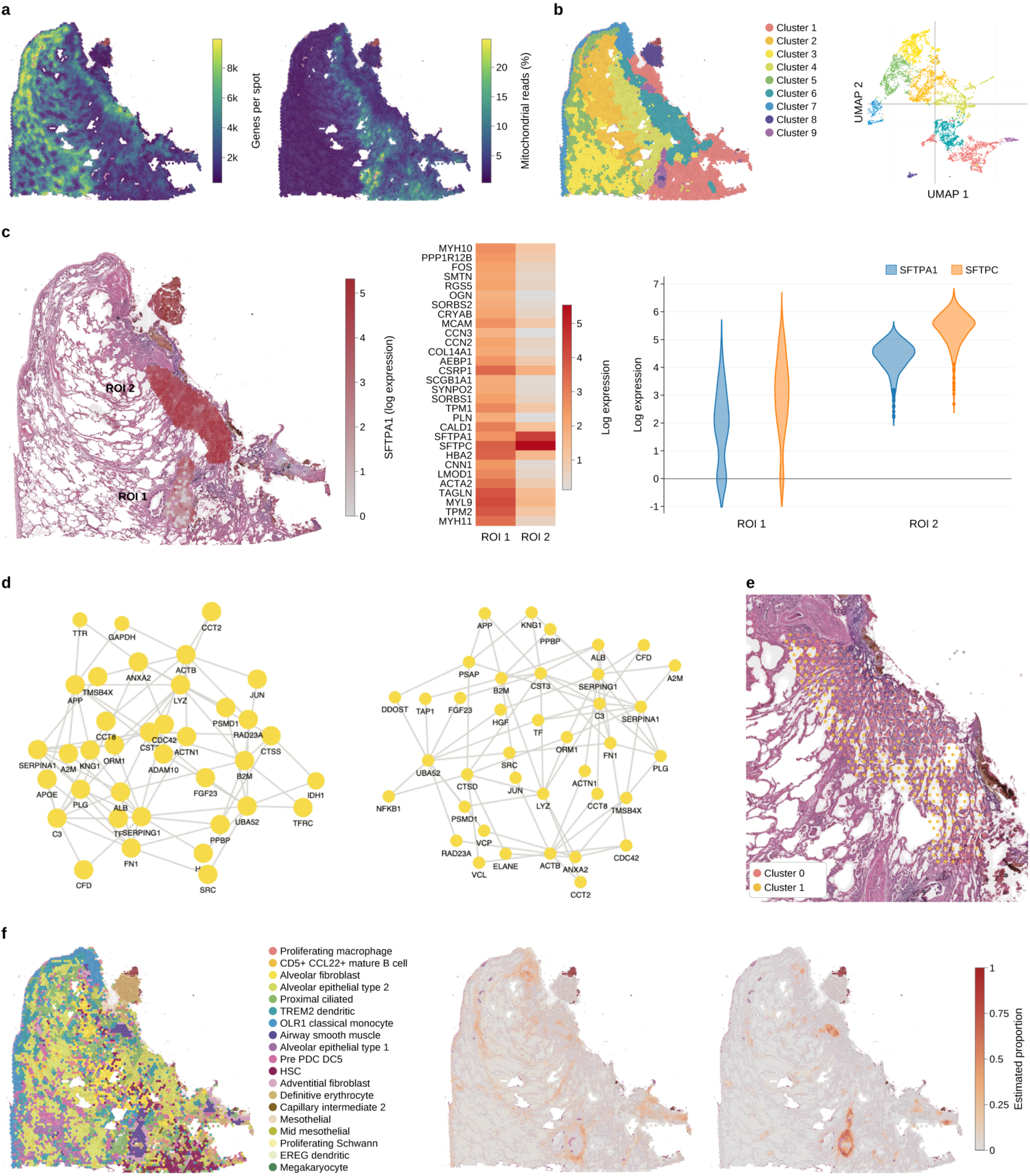
Representative analysis outputs from Digital Dissection using a human lung Visium tissue section. **a**, Quality control maps showing the number of detected genes (left) and percentage of mitochondrial reads (right) per spot. **b,** BANKSY cluster assignments displayed on the tissue image and in uniform manifold approximation and projection (UMAP) space. **c,** Expression analysis of two freehand regions of interest (ROIs) selected on the hematoxylin and eosin (H&E) image, showing *SFTPA1* expression in each region, a heatmap of the 30 most variable genes across the ROIs, and violin plots of *SFTPA1* and *SFTPC* expression. **d,** Protein–protein interaction (PPI) networks generated using Proteinarium for dendrogram groups C4 (left) and C8 (right). **e,** Seurat clustering of spots within ROI 2. **f,** CARD deconvolution showing the dominant inferred cell type per spot (left) and estimated proportions of adventitial fibroblasts (middle) and airway smooth muscle cells (right). Corresponding interface views are provided in Supplementary Figs. 4–6.

### Case Study 1: Glioblastoma

Glioblastoma exhibits spatially organized transcriptional profiles that are linked with distinct tumor microenvironments, including those implicated in treatment resistance^27,28^. We analyzed a publicly available human glioblastoma tissue section profiled with 10x Genomics Visium to examine regional differences in inferred PPI networks and evaluate agreement between Digital Dissection and conventional manual analysis. We compared QC filtering, clustering, and Proteinarium-based PPI network analysis outputs with an equivalent manual analysis in R using identical parameters. We then performed differential expression analysis, pathway enrichment, and AI-assisted exploration to characterize specific cluster groupings.

QC filtering retained 3,460 of 3,468 spots, and BANKSY identified 20 clusters based on gene expression and spatial context (Fig. 3a–c). To compare inferred PPI networks derived from the cluster expression profiles, we submitted the 100 genes with the highest mean raw counts from each cluster to Proteinarium. The resulting dendrogram grouped clusters according to network similarity. For exploratory analysis, we selected the branch in which clusters 4 and 14 grouped together (C15), followed by cluster 16 at the next hierarchical level (C14) (Fig. 3d).

**Fig. 3.**
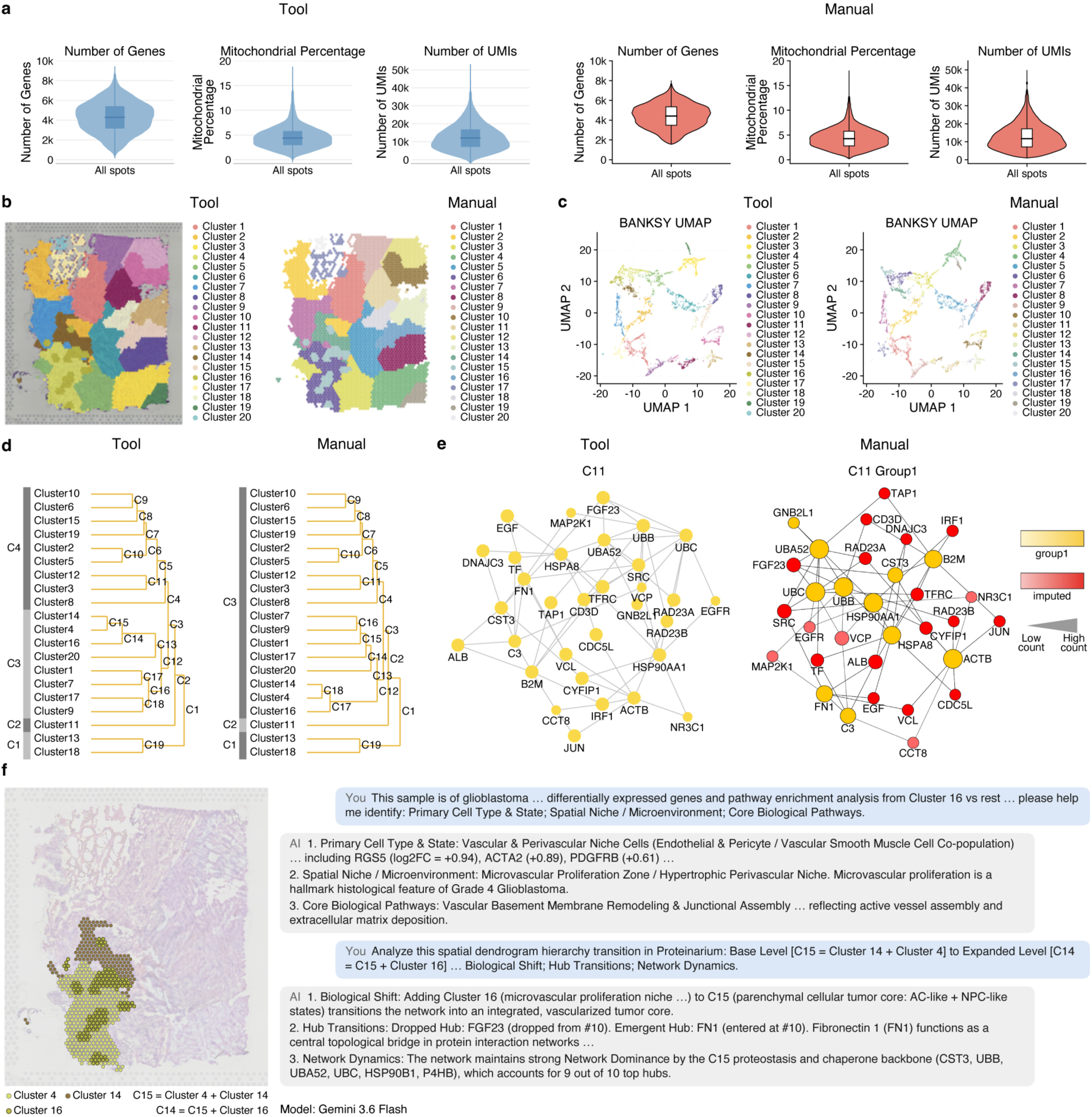
Glioblastoma analysis and validation. **a**, Distributions of detected genes, mitochondrial percentages, and unique molecular identifier (UMI) counts per spot from Digital Dissection (Tool) and manual analysis (Manual). Boxes indicate the median and interquartile range. **b,** BANKSY cluster assignments overlaid on the tissue image. **c,** UMAP embeddings of BANKSY clusters. **d,** Proteinarium dendrograms generated by the two workflows. **e,** Proteinarium-based PPI networks corresponding to group C11. Yellow nodes represent input proteins and red nodes represent intermediate proteins introduced during network construction (Manual). **f,** Example of AI-assisted interpretation of clusters 4, 14, and 16 and their network groupings using Gemini 3.6 Flash.

To characterize the clusters in this branch, we compared each cluster against the remaining spots using differential expression and pathway enrichment analyses. Cluster 16 showed higher expression of genes previously reported as markers of pericytes and other perivascular stromal cells, including *RGS5*, *ACTA2* and *PDGFRB*^29^. We then used Gemini 3.6 Flash through the AI-assisted interface to interpret these results in the context of glioblastoma tissue. The model proposed that cluster 16 represented a microvascular niche with potential involvement of vascular basement membrane remodeling (Fig. 3f).

We next compared the PPI networks of groups C15 and C14 to examine how the inclusion of cluster 16 affected their hub protein profiles. Nine of the ten highest degree hub proteins were shared between the groups, while FN1 appeared among the leading hubs in C14 in place of FGF23 in C15. Proteins involved in protein folding and proteostasis remained prominent in both networks. Gemini 3.6 Flash interpreted the appearance of FN1, a protein involved in extracellular matrix organization, as a possible indication of a greater vascular-associated component in C14 (Fig. 3f).

Manual quality-control filtering retained the same 3,460 spots as Digital Dissection, with closely matching distributions of detected genes, UMI counts, and mitochondrial percentages (Fig. 3a). Both workflows identified 20 BANKSY clusters, with similar spatial partitions and UMAP embeddings (Fig. 3b, c). The combined sets of the top 100 genes per cluster showed 98.75% overlap between the two analyses. Proteinarium reproduced the grouping of clusters 4, 14 and 16 in both workflows, although some dendrogram branches differed (Fig. 3d). Both workflows also identified the same 32 proteins in the PPI network for group C11 (clusters 3 and 12) (Fig. 3e).

### Case Study 2: Prostate acinar cell adenocarcinoma

In 2026, prostate cancer is projected to account for nearly one-third of all new cancer diagnoses in men in the United States^30^. Prostate cancer has among the highest five-year survival rates of any cancer type in the United States, in part due to the early detection of tumors in localized stages^30^. Prostate adenocarcinoma shows an altered spatial distribution of stromal cells compared with healthy prostate tissue, with specific stromal transcriptional states having been linked to metastatic progression^31,32^. To investigate how cellular composition relates to inferred PPI networks, we analyzed a publicly available 10x Genomics Visium formalin-fixed paraffin-embedded (FFPE) prostate section of invasive acinar adenocarcinoma. We used the Leiden algorithm implemented in Seurat to identify clusters, performed cell-type deconvolution using CARD, and applied PPI network analysis through Proteinarium.

Leiden clustering identified eight clusters within the prostate section (Supplementary Fig. 1c). CARD deconvolution of the full section estimated cancer epithelial cells and cancer-associated fibroblasts as the predominant populations. As cluster 1 showed a broader mixture of both estimated normal and malignant cell types than cluster 5, we selected these two clusters for further analysis to explore how their contrasting compositions relate to inferred PPI networks. Before examining the networks, we asked Gemini 3.6 Flash to predict the extent of hub protein overlap between the clusters. The model anticipated approximately 15–30% overlap and proposed ACTB, UBC, and XBP1 as possible shared hub proteins (Fig. 4a).

**Fig. 4.**
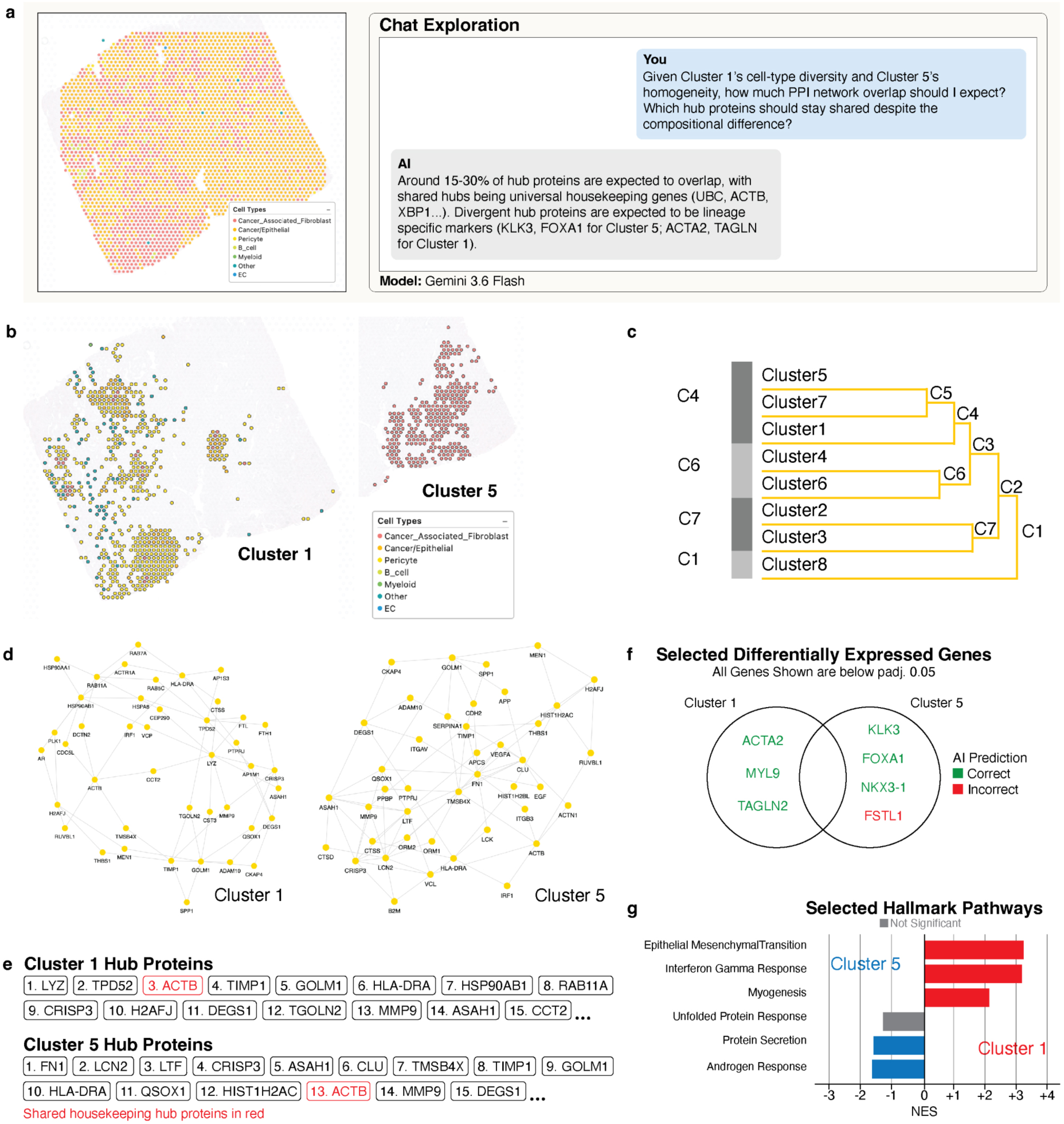
AI-assisted analysis of prostate acinar cell adenocarcinoma. **a**, Summary of AI-chat query and response regarding the cell-type composition of prostate acinar cell adenocarcinoma. Responses (from Gemini 3.6 Flash) are excerpted. **b,** CARD cell-type deconvolution restricted to spots from clusters 1 and 5, with estimated proportions shown separately for cluster 1 (left) and cluster 5 (right). **c,** Proteinarium dendrogram showing relationships among cluster-level PPI networks. **d,** Proteinarium-based PPI networks for cluster 1 (left) and cluster 5 (right). **e,** Top 15 hub proteins ranked by network degree for cluster 1 (top) and cluster 5 (bottom). Hub proteins predicted to be shared by the AI-assisted interface are highlighted in red. **f,** Differential expression results for seven genes proposed by the AI-assisted interface. Six of the seven genes were enriched in the predicted direction (*FSTL1* was predicted to be enriched in cluster 5 but showed higher expression in cluster 1). **g,** Hallmark pathway enrichment results for six pathways proposed by the AI-assisted interface, five of which showed significant enrichment in the predicted direction.

To characterize these clusters more closely, we repeated CARD deconvolution using only their constituent spots. The restricted analysis produced a more pronounced contrast in estimated cell type proportions than the full section analysis (Fig. 4b). Cluster 1 showed a high estimated proportion of pericytes, with smaller contributions from cancer epithelial cells, B cells, and endothelial cells, while cancer-associated fibroblasts still predominated in cluster 5 (Fig. 4b). Because CARD incorporates spatial relationships among spots, restricting the input may influence the resulting estimates.

For Proteinarium analysis, we selected the top 100 differentially expressed genes from each cluster. Despite the differences in their estimated cell-type composition, clusters 1 and 5 were grouped relatively close in the resulting dendrogram (Fig. 4c). Their inferred PPI networks shared eight of the 15 highest-degree hub proteins, including ACTB, TIMP1, and MMP9 (Fig. 4d,e). However, the leading hub proteins differed, with LYZ and TPD52 ranking highest in cluster 1 and FN1 and LCN2 in cluster 5. ACTB was the only protein to appear in both top 15 lists from the shared hub proteins predicted by Gemini (Fig. 4e).

Differential expression analysis provided additional evidence of transcriptional differences between the clusters. Cluster 1 showed higher expression of *ACTA2*, *MYL9* and *TAGLN2*, which encode proteins involved in contractile and cytoskeletal functions. In contrast, cluster 5 showed higher expression of *KLK3*, *FOXA1* and *NKX3-1*, which support a prostate epithelial transcriptional component (Fig. 4f). Pathway analysis further identified enrichment of myogenesis and epithelial mesenchymal transition in cluster 1 and androgen response in cluster 5 (Fig. 4g). Overall, six of seven gene expression predictions and five of six pathway predictions made by Gemini agreed with the observed enrichment directions.

Manual analysis retained the same 3,042 spots as Digital Dissection, with comparable distributions of detected genes, UMI counts, and mitochondrial percentages. Both workflows recovered eight Leiden clusters with similar spatial assignments and UMAP embeddings. CARD deconvolution of the full tissue section also yielded closely matching dominant cell type assignments (Supplementary Fig. 1a–d).

### Case Study 3: Lung adenocarcinoma

Alveolar epithelial progenitors have been identified in inflammatory niches during early lung adenocarcinoma development^33^. In a publicly available lung adenocarcinoma section from Peng et al.^33^ (GSM9226169), we combined whole-section clustering with freehand region of interest (ROI) analysis to explore transcriptional variation within a cluster with alveolar epithelial features. After QC filtering, 5,979 spots were retained, and Louvain clustering in Seurat identified nine clusters. We focused on cluster 2, which occupied tissue areas adjacent to cluster 0, a region with alveolar and inflammatory expression features (Supplementary Fig. 2c).

Differential expression analysis showed higher expression of *CEACAM6* and *GPRC5A* in cluster 2 relative to cluster 0. The alveolar type 1 cell marker *AGER*^34^ remained detectable and the proliferation markers *MKI67* and *TOP2A* were not elevated. These findings suggested an epithelial component with retained alveolar characteristics but no marked increase in proliferation marker expression relative to cluster 0. We next used Proteinarium to compare inferred PPI networks across clusters. Cluster 2 grouped with clusters 1, 3, and 0 in dendrogram group C6. PLG, a protein involved in fibrinolysis and extracellular proteolysis, was identified as a hub in this network. Drug repurposing analysis of the C6 network identified tranexamic acid and aminocaproic acid, two antifibrinolytic agents that target PLG^18^.

Although the cluster level analysis treated cluster 2 as a single group, its spots occupied both dispersed areas and a consolidated tissue region. We therefore used freehand selection to define ROI1 over the dispersed spots and ROI2 over the consolidated region (Fig. 5a). ROI1 showed higher expression of macrophage associated genes, including *APOE*, *APOC1*, *GPNMB* and *CTSB*, while ROI2 showed higher expression of caveolin genes (*CAV1* and *CAV2*), contractile genes (*MYLK*, *MYL9*), and immunoglobulin genes (*IGHM*, *IGKC*) (Fig. 5b). These findings revealed transcriptional variation that was not resolved by the original cluster assignment.

**Fig. 5.**
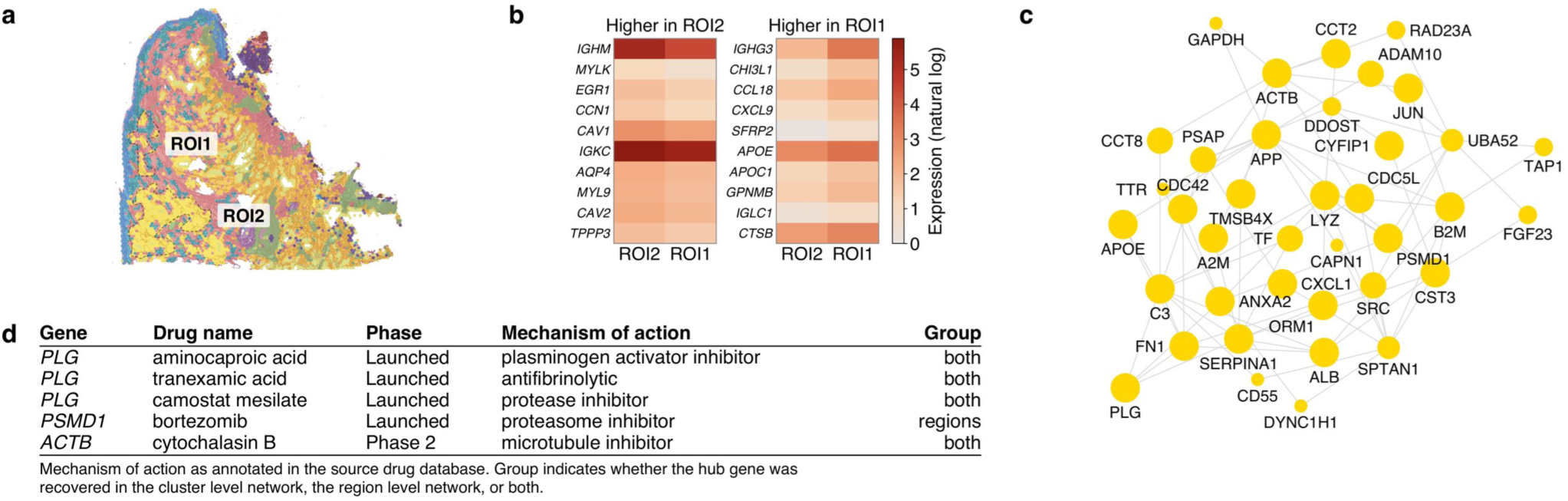
ROI analysis of a lung adenocarcinoma section with Digital Dissection. **a**, Two freehand regions of interest (ROIs) over dispersed spots (ROI1) and a consolidated region (ROI2) of cluster 2 on the hematoxylin and eosin (H&E) tissue image (GSM9226169). Spot colors indicate Seurat clusters obtained from the Louvain algorithm. **b,** Genes with higher mean expression in ROI2 (left) and ROI1 (right) (natural log scale). **c,** PPI networks generated from the two ROIs (group C1). **d,** Drug targets for hub proteins queried from the Broad Institute Drug Repurposing Hub. The Group column indicates whether each hub gene was identified in the ROI-level network, cluster-level network, or both.

We then performed Proteinarium analysis using the two ROIs to compare the resulting PPI network with the earlier cluster level analysis (Fig. 5c). Drug repurposing analysis identified PLG and ACTB among hub proteins with catalog matches at both levels. The ROI analysis additionally identified PSMD1, which the drug repurposing catalog linked to bortezomib, a proteasome inhibitor used to treat hematologic malignancies (Fig. 5d). These results demonstrate how ROI selection can reveal additional network features and drug repurposing matches that are not recovered from broader cluster groupings. Additional comparisons with manual analysis of this section, including quality-control metrics, Louvain clustering, Proteinarium dendrograms, and an example PPI network and drug annotations, are provided in Supplementary Fig. 2a–f.

### Case Study 4: Non-small cell lung cancer immunotherapy nonresponse

Primary resistance to immune checkpoint inhibition remains common in non-small cell lung cancer (NSCLC), with diverse underlying mechanisms^35^. To investigate biological pathways in the context of immunotherapy resistance, we applied BANKSY clustering and pathway enrichment analysis to a pretreatment NSCLC biopsy (GSM8855717)^26^ from a patient who did not respond to nivolumab, an anti–PD-1 immune checkpoint inhibitor used to treat NSCLC.

BANKSY clustering identified ten spatial clusters (Fig. 6a). Cluster 9 occupied a localized tissue region with elevated expression of the epithelial marker *KRT7* (Fig. 6b). The cluster also showed higher expression of *S100A9* and *LCN2* relative to most other clusters (Fig. 6c). Both genes are involved in impaired antitumor immunity or reduced response to immune checkpoint inhibition^36,37^. We therefore examined pathway enrichment in cluster 9 to investigate signaling programs present in this region.

**Fig. 6.**
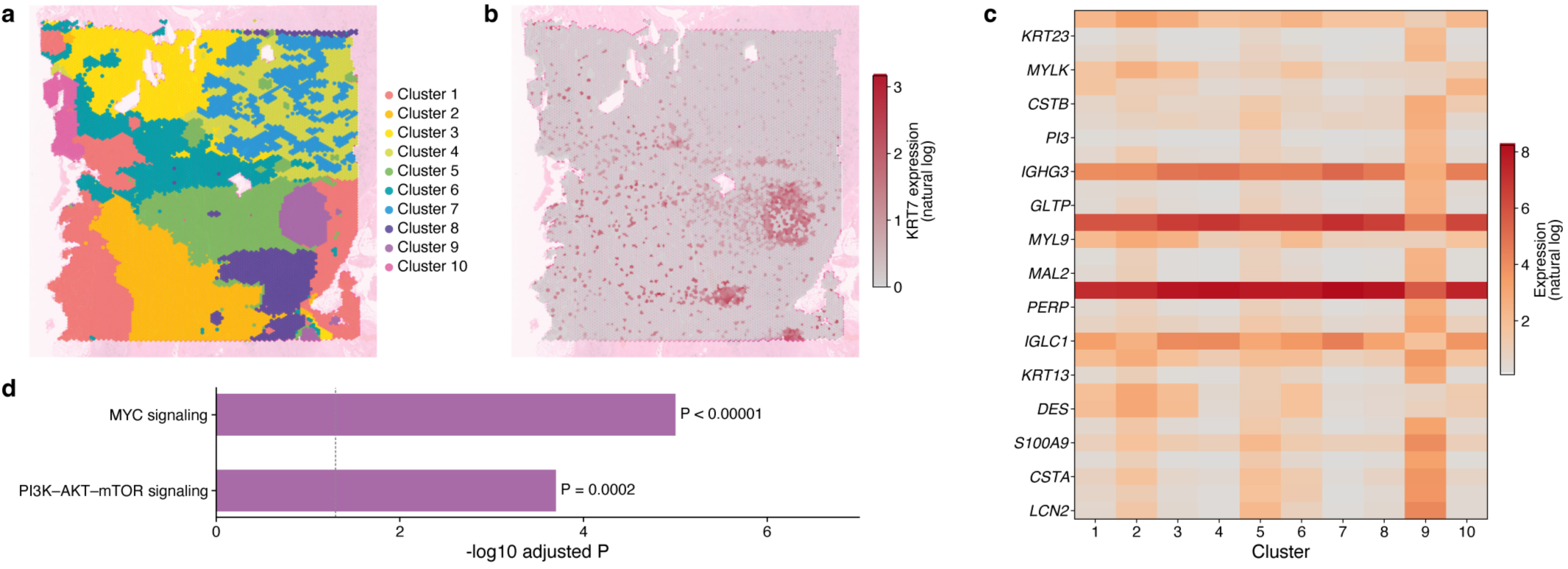
Spatial analysis of a pretreatment NSCLC biopsy from a nivolumab non-responder. **a**, BANKSY clusters overlaid on the hematoxylin and eosin (H&E) tissue image (GSM8855717). **b,** *KRT7* (CK7) expression (natural log scale). **c,** Total normalized expression of the most variable genes per cluster calculated by summing expression across spots (natural log scale). **d,** Enrichment of MSigDB Hallmark gene sets related to MYC signaling and PI3K–AKT–mTOR signaling in cluster 9 (Benjamini–Hochberg-adjusted *P* values). The dashed line indicates adjusted *P* = 0.05.

Using the differential expression results for cluster 9, pathway enrichment analysis identified MYC signaling and PI3K–AKT–mTOR signaling (Fig. 6d). We prompted Gemini 3.6 Flash through the AI-chat interface to interpret these findings. The model linked MYC signaling to metabolic reprogramming and cell proliferation, and PI3K–AKT–mTOR signaling to anti-apoptotic processes. Previous studies have shown that MYC regulates the immune checkpoint proteins CD47 and PD-L1^38^, while PTEN loss leading to activation of PI3K signaling promotes resistance to T cell-mediated immunotherapy^39^.

### Comparative Analysis of Digital Dissection and Spatial Transcriptomics Analysis Tools

We compared Digital Dissection with existing open-source spatial transcriptomics platforms across analytical capabilities, including data input, QC, clustering, region-of-interest analysis, visualization, cell-type deconvolution, network analysis, and workflow reproducibility. Each feature was assigned an operational definition and considered fully supported only if accessible through the primary user interface without external scripting (Supplementary Table 2). Features requiring additional scripting or plugins were classified as partially supported. We limited the comparison to platforms with an associated peer-reviewed publication and publicly accessible source code. Supplementary Table 1 demonstrates the comparison against Samui, semla, spatialGE, spatialLIBD, SpatialView, and VST-DAVis. Among the seven platforms compared, Digital Dissection was the only tool to support both PPI network analysis and drug repurposing directly through the primary interface.

### Computational performance

We assessed Docker deployment and analysis performance across different computational configurations. Docker images were built for 12 combinations of analytical methods on five computing environments. Depending on the selected methods and computer, total build times ranged from 2.8 to 38.1 minutes, with resulting image sizes of 1.62 to 4.31 GB (Supplementary Note 1 and Supplementary Tables 3–5). To evaluate performance on larger datasets than the standard Visium sections examined above, we measured interface execution times in two runs (D1 and D2) on one colorectal cancer Visium HD section^40^, performed on different machines with different analysis settings, which retained 76,736 and 187,617 spots after QC. For the run retaining 187,617 spots, Seurat clustering required approximately 6 minutes, BANKSY clustering 12 minutes, and differential expression 3 minutes (Supplementary Note 2 and Supplementary Tables 6 and 7). These measurements provide descriptive estimates of performance under the tested configurations.

## Discussion

Digital Dissection enables users to perform exploratory spatial transcriptomics analyses using an interactive interface. To demonstrate the questions the tool can be used to explore, we analyzed four tissue sections using a different combination of methods in each analysis and compared QC, clustering, Proteinarium PPI network, and CARD deconvolution results against a manual workflow in R. The case studies examined PPI network relationships among glioblastoma clusters, cellular composition and PPI network features in prostate cancer, gene expression differences within a lung adenocarcinoma cluster using ROI selection, and pathway enrichment in a biopsy from an immunotherapy nonresponder. Outputs from the tool closely matched results from manual analyses.

Compared with existing interactive spatial transcriptomics tools, Digital Dissection extends the analysis to network and drug annotation results that can be used to generate mechanistic hypotheses. A main advantage of the tool is freehand ROI selection, which allows users to define tissue regions based on histological features rather than from expression alone. Proteinarium enables comparison of inferred PPI networks across clusters and ROIs, while network hub proteins can be matched to existing compounds in the Broad Drug Repurposing Hub. The optional language model interface supports interpretation of analysis results, and session logs preserve analytical configurations for future review and reuse. Among the seven platforms evaluated, Digital Dissection was the only tool to fully support all assessed capabilities through its primary interface, combining freehand ROI comparisons, cell-type deconvolution, PPI network analysis, drug repurposing lookup, and AI-assisted interpretation (Supplementary Tables 1 and 2).

Digital Dissection has several limitations. Cell-type deconvolution is currently restricted to CARD, so users cannot compare estimates across methods. Additional methods can be added to the catalog, but most are computationally intensive and better suited to a high-performance computing cluster, where deploying the Docker stack is not straightforward. Pathway enrichment is limited to preranked gene set enrichment analysis, so an unranked gene list such as identified hub proteins cannot be tested for over-representation. Visium HD sections are supported through the sketch-based clustering pipeline, but the memory and processing requirements may exceed those provided by typical desktop hardware. We plan to extend the tool with input support beyond Visium, improved performance on Visium HD sections, comparison of multiple sections within one session, and additional pathway analysis methods.

## Methods

### Architecture

Digital Dissection is deployed using Docker Compose to provide a consistent computational environment. The deployment is assembled on demand from a catalog of analysis methods. Users select methods through a pipeline builder interface, and Digital Dissection builds the corresponding container images with the required dependencies.

The architecture consists of three components, a Python Flask API (Flask 3.1.1, Python 3.12), an R/Plumber API (plumber 1.2.2, R 4.4.1), and an Nginx reverse proxy (Alpine) that serves the client-side application (Supplementary Fig. 3). The frontend is developed in HTML/CSS/JavaScript and renders interactive graphics using Plotly^41^ (2.27.0), force-graph^42^ (v1), 3d-force-graph^43^ (1.79.1), three-spritetext^44^ (1.8.0), and three.js^45^ (r160) libraries. The Flask service handles asynchronous client requests and executes Python-based analysis tasks. QC filtering and ROI mask extraction use NumPy 1.26.4 and OpenCV 4.10.0.84. Differential expression is implemented using SciPy 1.14.1, and compositional analysis uses scikit-bio 0.6.2, esda 2.6.0, libpysal 4.12.1, and pandas 2.2.3. PPI network analysis uses the Proteinarium Java application^14^, and hub protein identification and drug repurposing are implemented in Python. Clustering and cell-type deconvolution are executed by R using Seurat^7^, BANKSY^12^, and CARD^13^, with requests routed through the internal Docker network.

External dependencies and reference data are mounted as read-only volumes. These include Proteinarium, reference marker gene panels sourced from CellMarker 2.0^46^, Cell Taxonomy^47^, and MSigDB GSEA C8^48^, and the drug repurposing catalog curated from the Broad Institute Drug Repurposing Hub^18^. An optional AI-assisted chat interface connects to the OpenAI, Anthropic, or Gemini API using a user-supplied API key. Supported models include GPT-5.5, GPT-5.4, and GPT-5.4-mini^20^; Claude Opus 4.7, Sonnet 4.6, and Haiku 4.5^21^; and Gemini 3.6 Flash and 2.5 Pro^22^. Session logs are stored locally for troubleshooting and are accessible to the user at the end of each session.

### Preprocessing

#### Input data

Digital Dissection accepts spatial transcriptomics datasets supplied in the expected input formats. Required input files include a high-resolution tissue image, a scale factor file (JSON), a tissue positions list file (Parquet or CSV), and a filtered feature-barcode count matrix (HDF5). Data processed by Space Ranger^49^ satisfies these requirements without additional modification. Alternatively, Digital Dissection can generate a 10x-compatible HDF5 count matrix from separately uploaded barcode, feature, and matrix files (Supplementary Fig. 4a). Digital Dissection rescales spot coordinates from full-resolution image coordinates using the supplied high-resolution scale factor. To match barcodes between the count matrix and tissue positions file, Digital Dissection normalizes barcode identifiers by converting them to lowercase and removing the terminal ‘-1’ suffix. The normalized identifiers are also used to associate each spot with its cluster assignment.

#### QC Filtering

For each spot, Digital Dissection computes the total number of unique molecular identifiers (UMIs), the number of genes detected, and the percentage of counts assigned to mitochondrial genes, identified by the “MT-” prefix in human gene nomenclature. Users may optionally filter spots with suggested default thresholds of at least 500 genes detected, no more than 10,000 genes detected, a maximum number of 100,000 UMIs, and a maximum mitochondrial count fraction of 25%. These filter thresholds exclude spots with unusually low or high gene counts, excessive UMI counts, or elevated mitochondrial content from downstream analyses. Users can adjust each threshold and visualize QC metrics using violin plots or as continuous color overlays on the tissue spot map (Supplementary Fig. 4b,c).

#### Tissue Overlay

The tissue overlay uses a Plotly chart to display the tissue image and spatial spots, with an HTML canvas layer positioned above it to support freehand drawing. Spots are positioned using the image coordinates calculated during input processing. Canvas pixel coordinates are mapped to the Plotly coordinate system using its internal pixel-to-linear conversion function. If this function is unavailable, the tool uses ratio-based alignment.

### Spatial clustering

#### Seurat Clustering

Digital Dissection clusters spots with Seurat in R 4.4.1 (Seurat 5.1.0, SeuratObject 5.0.2). Users can filter genes by the minimum number of spots in which they are detected (default 50) and by their minimum total count (default 0). Raw expression counts are normalized using Seurat’s LogNormalize method, which divides counts by the total UMIs per spot, scales them by 10,000, and applies a log1p transformation. The top 2,000 highly variable genes (HVGs) are then selected by default using FindVariableFeatures with the variance-stabilizing transformation (vst) method. Clustering can be performed on all QC-filtered spots, or a subset of those spots within an ROI. After preprocessing, Digital Dissection selects one of two clustering workflows based on dataset size. For datasets containing 50,000 or fewer spots, the standard Seurat workflow is used. Expression values for the selected HVGs are centered and scaled to unit variance using ScaleData before principal component analysis (PCA).

For larger datasets, including Visium HD, Digital Dissection uses the Seurat v5 sketch-based workflow. The SketchData function selects a subset of spots (default m = 50,000) using leverage-score sampling, which preferentially retains spots from rare transcriptional populations.

HVGs are reselected from the sketched dataset using the vst method, after which expression values are centered and scaled before PCA. After clustering the sketch, ProjectData projects the full QC-filtered dataset into the sketch based PCA space obtained and transfers cluster labels to the remaining spots using neighbor-based label transfer.

In both pipelines, Digital Dissection constructs a shared nearest-neighbor (SNN) graph from the first 50 principal components with 20 neighbors per spot (FindNeighbors, dims = 1:50, k.param = 20). The clustering algorithms available include Leiden, Louvain, Louvain with multi-level refinement, and smart local moving (SLM), each set to a default resolution of 0.5 (FindClusters, resolution = 0.5). For visualization, a two-dimensional UMAP embedding is computed from the same 50 principal components (RunUMAP, dims = 1:50) (Supplementary Fig. 4d,e). In the sketch-based workflow, UMAP is fitted to the sketched dataset, and the remaining spots are projected into this embedding using ProjectData.

#### BANKSY Clustering

Digital Dissection performs spatial clustering using BANKSY (Banksy 1.0.0) in R. The same gene-filtering thresholds available for Seurat can be applied. Spots with zero library size and genes with zero total counts are removed before normalization. Counts are log-normalized to select the top 2,000 HVGs by default using FindVariableFeatures with the vst method. The raw count matrix is then restricted to these genes and normalized by dividing each spot’s counts by its library size and multiplying by the mean library size across spots.

BANKSY incorporates spatial context directly into the feature space by combining each spot’s expression profile with the weighted mean expression of its 15 nearest spatial neighbors by default. The contribution of neighboring spots relative to each spot’s own expression is controlled by the spatial weighting parameter λ (default = 0.2), with larger values assigning greater weight to neighborhood expression. PCA is performed on the resulting BANKSY feature matrix, retaining the first 20 principal components for clustering. Available algorithms include Leiden, Louvain, k-means, and mclust (Supplementary Fig. 4d). For Leiden and Louvain, a shared nearest-neighbor graph is constructed from the principal components using 50 neighbors per spot by default. An optional azimuthal Gabor filter (use_agf, disabled by default) incorporates directional variation in local gene expression using a larger spatial neighborhood (k = 30). Unlike the sketch-based Seurat workflow, BANKSY performs clustering directly on the full set of eligible spots without subsampling.

### Cell-type deconvolution

#### Marker Panel Curation

The marker gene panels are curated from CellMarker 2.0, Cell Taxonomy, and Molecular Signatures Database (MSigDB) GSEA C8. We restricted the databases to human marker genes, selected records using tissue-specific keywords, and grouped the corresponding genes by cell type. Cell types with fewer than 20 unique marker genes were excluded. We merged cell types with a Jaccard similarity greater than 0.90 between their marker gene sets by combining their markers and retaining both cell-type names in the merged label. Tissue-specific marker panels containing more than 10 cell types after filtering were retained and saved as RData files.

#### CARD

CARD (version 1.1) estimates cell-type proportions in spatial transcriptomics data while accounting for spatial correlation across neighboring spots through a conditional autoregressive model. Digital Dissection supports both reference-based CARD, which uses a user-provided scRNA-seq reference, and reference-free CARD (CARDfree), which estimates latent components using marker gene panels without requiring single-cell reference data.

### Reference-free mode

Digital Dissection creates a CARDfree object using createCARDfreeObject, with the selected marker gene panel, spatial count matrix, and spot coordinates as inputs. The tool includes tissue-specific marker panels curated from CellMarker2.0, Cell Taxonomy, and MSigDB GSEA C8, and supports custom panels in .csv, .csv.gz, or .rds format. The number of cell types in the marker panel determines the number of latent components estimated by CARDfree. Cell types with fewer than 20 marker genes are excluded by default.

To annotate the latent components, Digital Dissection first rescales their gene loadings to [0, 1] using min–max normalization. For each component and candidate cell type, a term frequency–inverse document frequency (TF–IDF) score is calculated by summing the normalized loadings of its marker genes, weighted by their inverse document frequency (IDF). The IDF for each gene is defined as the logarithm of the total number of cell types divided by the number of marker sets containing that gene. Each component is assigned the cell-type label with the highest score. To assess marker gene enrichment for each latent component, Digital Dissection selects the top 50 genes by loading by default and tests their overlap with each candidate cell-type marker set using a one-sided hypergeometric test, with all genes as the background. P values are adjusted using the Benjamini–Hochberg procedure across all component to cell-type pairs, and the adjusted P value for each assigned label is reported (Supplementary Fig. 5a). When multiple latent components receive the same cell-type annotation, their spot-level proportions are summed to produce an aggregated estimate for that label. Individual components remain available for inspection, and the largest adjusted P value among the associated components is reported for the aggregated label.

### Reference-based mode

For reference-based deconvolution, users provide a raw scRNA-seq count matrix and a metadata table (.tsv, .csv, or .gz), specifying the columns containing cell barcodes, cell-type annotations, and sample identifiers. Digital Dissection constructs a CARD object from the scRNA-seq reference, its associated metadata, the spatial count matrix, and spot coordinates. Cell-type labels are obtained directly from the reference metadata, without requiring the latent-component annotation procedure used in CARDfree.

For visualization, each spot is assigned the cell type with the highest estimated proportion. The tissue overlay can display either these dominant cell-type labels or the estimated proportions for individual cell types. Deconvolution can also be restricted to the spots within a selected ROI, and average cell-type proportions can be summarized for a selected cluster (Supplementary Fig. 5b,e).

### Compositional analysis of cell-type proportions

#### Compositional Data Analysis

Because CARD estimates cell-type proportions that sum to one within each spot, Digital Dissection applies log-ratio transformations before correlation and spatial autocorrelation analyses. Supported transformations include centered log-ratio (CLR), additive log-ratio (ALR), and isometric log-ratio (ILR). Pairwise Spearman rank correlations are calculated across spots using the transformed values. Spatial autocorrelation is quantified using Moran’s I with a six-nearest-neighbor spatial weights matrix (k = 6). Statistical significance is assessed using 999 random permutations (Supplementary Fig. 5c,d).

### Region-of-interest selection and expression analysis

#### ROI Selection

Users can define regions of interest (ROIs) by drawing freehand over the tissue image. Digital Dissection uses a point-in-polygon test implemented with Matplotlib to identify spots within each ROI. The polygon vertices are stored as pixel coordinates and rasterized into a mask. The mask and tissue image are cropped to the polygon’s bounding box, and the mask is used as the alpha channel to generate an ROI image with a transparent background. The cropped image is then displayed in the interface. Users can annotate each cropped ROI and save multiple ROIs per session (Supplementary Fig. 6a).

#### Gene Expression Analysis

Gene expression within each ROI can be aggregated across spots by sum or mean. Expression values can be reported as raw counts, counts per 10,000 (CP10K), or log-transformed values using natural, base-2, or base-10 logarithms. Users can exclude mitochondrial, ribosomal, LINC, LOC, ORF, and miRNA genes from the analysis. Users can generate bar charts and heatmaps for the top 30 genes by aggregated expression (by default) and violin plots for selected genes. Individual gene expression can also be visualized on the tissue overlay, with spot coordinates and expression values available in tabular format.

#### Differential Expression Analysis

Differential expression analysis supports comparisons between two ROIs, two clusters, or an ROI and the remaining spots in the tissue section. To accommodate larger datasets such as Visium HD, users can specify a maximum number of spots per comparison group. Groups exceeding this limit are randomly subsampled before differential expression analysis. Expression counts are normalized by library size to CP10K and natural log-transformed after adding a pseudocount. Differential expression between groups is assessed for each gene using the Wilcoxon rank-sum test on the transformed values. Log2 fold change is calculated from the mean CP10K expression in each group. P values are adjusted for multiple testing using the Benjamini–Hochberg procedure. The output includes log2 fold change, adjusted P values, mean CP10K expression, and the percentage of spots expressing each gene in both groups. Genes are ranked by adjusted P value, with the top 50 displayed by default (Supplementary Fig. 6b).

#### Pathway Enrichment Analysis

Pathway enrichment analysis uses the full ranked gene list from a completed differential expression comparison. Digital Dissection performs preranked gene set enrichment analysis (GSEA) using fgsea^50^, with genes ranked by the centered Mann–Whitney U statistic. Human pathway gene sets are obtained from a user-selected MSigDB collection or subcollection. Gene sets are retained if the number of genes represented in the ranked list falls within the specified size range (default 15–500). The output includes enrichment scores (ES), normalized enrichment scores (NES), nominal P values, Benjamini–Hochberg adjusted P values, and leading-edge genes for each gene set.

### Protein–protein interaction network analysis

#### Proteinarium

Proteinarium^14–17^ is a multi-sample protein–protein interaction (PPI) analysis tool that constructs sample-specific networks from known and predicted interactions in the STRING database^51^ (v11.0). For each sample, Proteinarium maps the input genes to their corresponding proteins and identifies shortest paths between protein pairs within the STRING network. The input proteins and any intermediate proteins along these paths form a sample-specific PPI network. Samples are then hierarchically clustered according to network similarity, with branches of the resulting dendrogram representing groups of samples with related interaction networks (Supplementary Fig. 6d).

Digital Dissection executes Proteinarium as a Java subprocess. Each cluster is represented by its top K genes (default K = 100), selected either by mean raw expression or differential expression. For differential expression, each cluster is compared with the remaining clusters within the selected ROI, or across the entire tissue section if no ROI is selected. If the total spot count exceeds a user-defined maximum, the tool draws a single random subset for each cluster without replacement in proportion to the cluster size. This subset is reused for all comparisons. The genes are ranked by adjusted P value, with the option to select only genes enriched in the cluster (positive log2 fold change) or genes differentially expressed in either direction. Digital Dissection generates a configuration file using Proteinarium’s default parameters and executes the network analysis. The resulting dendrogram is displayed in the interface, while PPI networks are rendered using force-directed layouts in two dimensions (force-graph) or three dimensions (3d-force-graph), with node labels generated using three-spritetext.

### Hub protein identification and drug repurposing

#### Drug Repurposing

For each selected PPI network, Digital Dissection calculates node degree as the number of incident edges and identifies the ten highest-degree nodes as hub proteins by default. The corresponding genes are queried against the Broad Institute Drug Repurposing Hub catalog. For each match, the tool reports the compound name, clinical phase, mechanism of action, disease area, and indication (Supplementary Fig. 6e).

### AI-assisted exploration

#### Large Language Model Interface

Digital Dissection provides an optional conversational interface for querying large language models (LLMs) from OpenAI, Anthropic, or Google using a user-supplied API key. The API key is retained only in memory and must be re-entered after a page reload or session restart. For each query, the tool constructs a structured summary of the selected spots, including the 100 most highly expressed genes, the mean number of detected genes per spot, and cluster composition. Differentially expressed genes are also included when the selection is a proper subset of the dataset. A domain-specific system prompt directs the model to suggest cell-type identities, identify potential QC issues, and recommend further analyses (Supplementary Fig. 6f). Model responses are advisory and do not alter the computational results generated by the analysis methods.

## Data availability

All four tissue sections analyzed in this study are publicly available and no new primary data were generated. The glioblastoma section is the 10x Genomics Visium Spatial Gene Expression dataset Human Glioblastoma: Whole Transcriptome Analysis^23^. The prostate section is the 10x Genomics Visium Spatial Gene Expression dataset Human Prostate Cancer, Acinar Cell Carcinoma (FFPE)^24^. The single-cell RNA sequencing (scRNA-seq) reference used for CARD deconvolution of the prostate section was obtained from the Single Cell Portal (study SCP3121) accompanying Roels et al.^52^. The lung adenocarcinoma section is available from the Gene Expression Omnibus under accession GSM9226169, within series GSE307534^25^. The non-small cell lung cancer biopsy is available from the Gene Expression Omnibus under accession GSM8855717^26^. The colorectal Visium HD dataset used for runtime measurements is the 10x Genomics dataset Visium HD Spatial Gene Expression Library, Human Colorectal Cancer (FFPE)^40^. All 10x Genomics datasets are distributed under the Creative Commons Attribution 4.0 International (CC BY 4.0) license.

## Code availability

Digital Dissection is open source and available at https://github.com/alperuzun/Digital-Dissection.

## Acknowledgements

[To be added.]

## Author contributions

[To be added.]

## Funding

[To be added.]

## Competing interests

[To be added.]

## Supplementary Materials

**Supplementary Figure 1.** Comparison of Digital Dissection and manual analyses of a prostate adenocarcinoma Visium section, including quality-control metrics, UMAP embeddings, spatial cluster assignments, and CARD dominant cell-type assignments.

**Supplementary Figure 2.** Comparison of Digital Dissection and manual analyses of a lung adenocarcinoma Visium section (GSM9226169), including quality-control metrics, UMAP embeddings, spatial clustering, Proteinarium dendrograms and PPI networks, and example drug-repurposing annotations.

**Supplementary Figure 3.** System architecture of Digital Dissection, including the Docker image build pipeline, Python and R APIs, shared job storage, and reference resources.

**Supplementary Figure 4.** Data input, QC and clustering in Digital Dissection, including Space Ranger file upload, QC metrics and filtering parameters, Seurat and BANKSY clustering settings, and spatial cluster assignments.

**Supplementary Figure 5.** Cell-type deconvolution in Digital Dissection, including CARD settings, cell type estimates within selected tissue regions, correlations and spatial autocorrelation of estimated cell type proportions, and cluster level deconvolution results.

**Supplementary Figure 6.** Region of interest analysis, protein interaction networks, drug repurposing and AI interpretation in Digital Dissection, including freehand ROI selection, differential expression and pathway enrichment, Proteinarium networks, hub protein drug repurposing results, and AI chat.

**Supplementary Note 1.** Computational benchmarking of Docker image builds across five systems (S1–S5), including build procedures and computational environments.

**Supplementary Note 2.** Interface runtime measurements for two runs (D1 and D2) on one colorectal Visium HD section, including timed operations, completion endpoints, and measurement limitations.

**Supplementary Table 1.** Feature comparison of Digital Dissection and open-source spatial transcriptomics analysis platforms.

**Supplementary Table 2.** Operational definitions of the features compared in Supplementary Table 1.

**Supplementary Table 3.** Overall Docker image build times for selected method configurations across systems S1–S5.

**Supplementary Table 4.** Docker image sizes for selected method configurations across systems S1–S5.

**Supplementary Table 5.** Separate R-API and Python-API Docker image build times for selected method configurations across systems S1–S5.

**Supplementary Table 6.** Interface execution times for analysis operations performed in runs D1 and D2 on one colorectal Visium HD section.

**Supplementary Table 7.** Analysis parameters used for the D1 and D2 runtime measurements reported in Supplementary Table 6.

## Notes

https://github.com/alperuzun/Digital-Dissection

### Competing Interest Statement

The authors have declared no competing interest.

