## Supplementary Information for "Digital Dissection: An Interactive Web Tool for Spatial Transcriptomics Analysis"

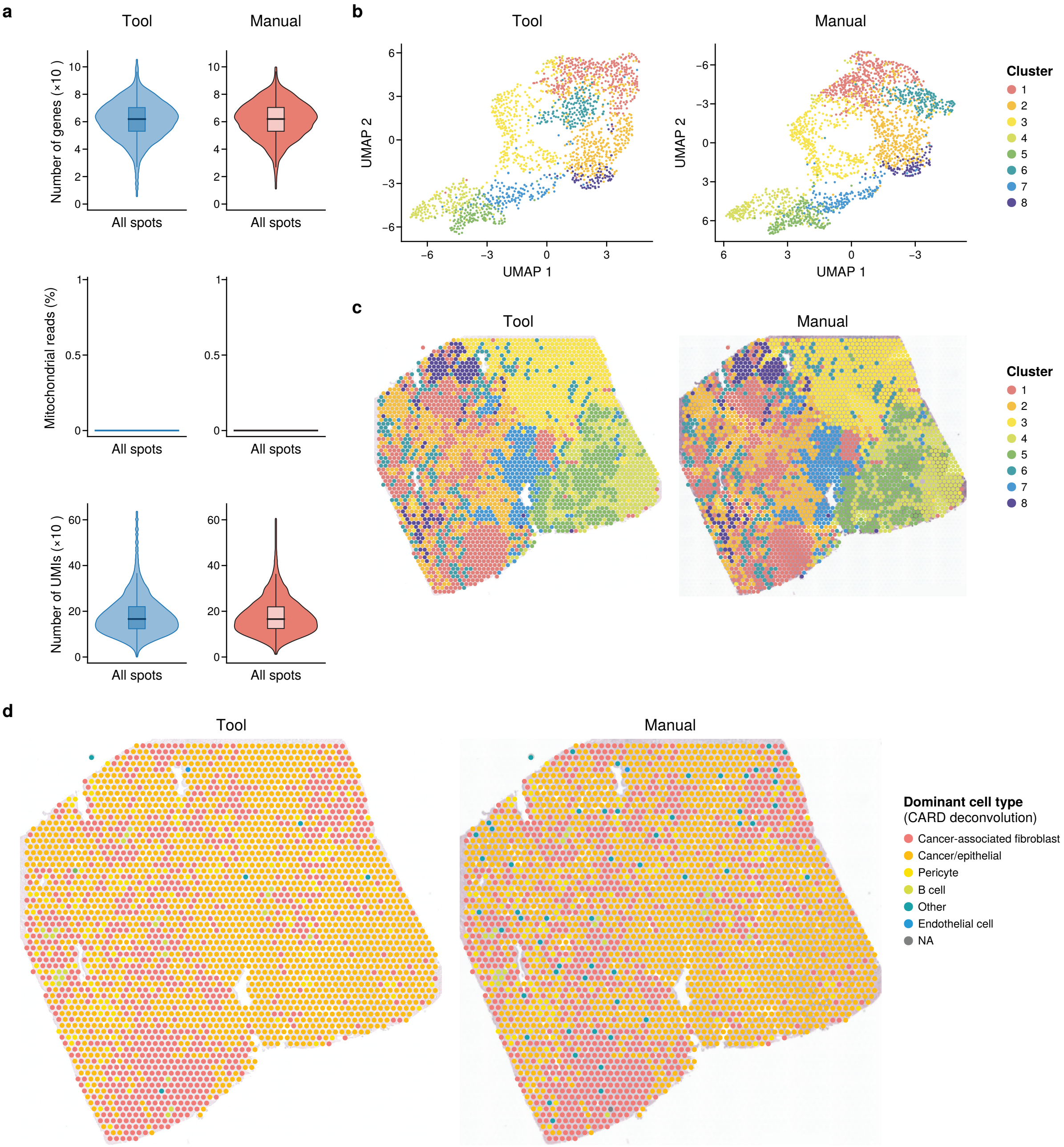


**Supplementary Figure 1 | Comparison of Digital Dissection and manual analyses of prostate adenocarcinoma.** **a,** Distributions of the number of detected genes, percentage of mitochondrial reads and number of unique molecular identifiers (UMIs) per spot for Digital Dissection (Tool) and the manual analysis (Manual). Boxes indicate the median and interquartile range. **b,** Uniform manifold approximation and projection (UMAP) representations of the eight Seurat Leiden clusters. **c,** Spatial distribution of cluster assignments across the prostate tissue section. **d,** Dominant cell-type assignments obtained with CARD deconvolution. Results from Digital Dissection and the manual workflow are displayed side by side throughout.

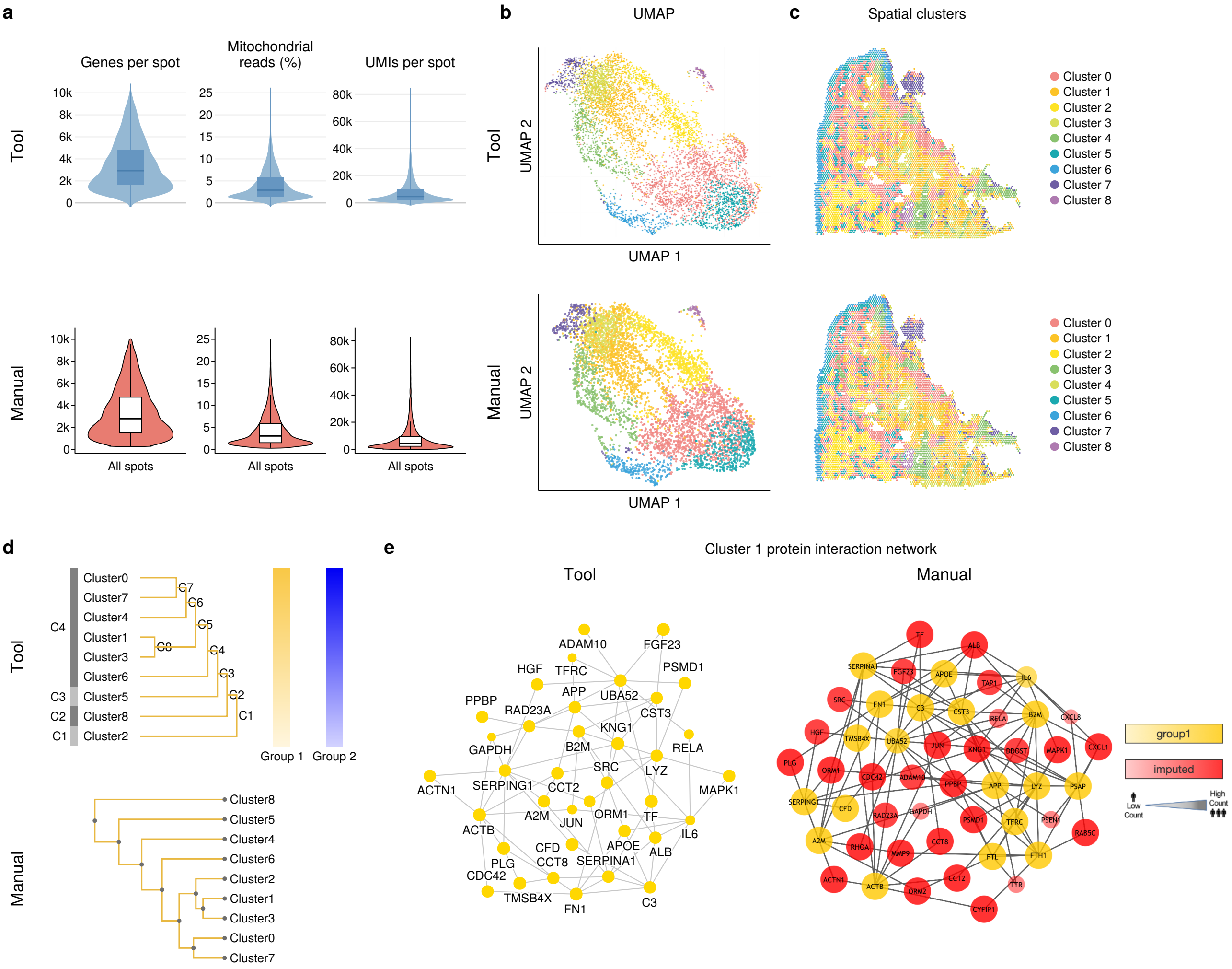


**f** Drug repurposing table from the Tool (first 10 rows)

| Gene | Drug name | Phase | Mechanism of action | Disease area | Indication |
| --- | --- | --- | --- | --- | --- |
| LYZ | arsanilic-acid | Phase 1 | | | |
| LYZ | dodecyl-sulfate | Preclinical | | | |
| LYZ | L-aspartic-acid | Launched | metallic radical formation stimulant | | |
| LYZ | sucrose | Launched | | | |
| IL6 | andrographolide | Phase 2 | tumor necrosis factor production inhibitor | | |
| IL6 | atiprimod | Phase 2 | JAK inhibitor \| STAT inhibitor | | |
| IL6 | butein | Preclinical | EGFR inhibitor \| SRC inhibitor | | |
| IL6 | CKD-712 | Phase 1 | NFkB pathway inhibitor | | |
| IL6 | CPI-203 | Preclinical | bromodomain inhibitor | | |
| IL6 | crisaborole | Launched | phosphodiesterase inhibitor | dermatology | dermatitis |

**Supplementary Figure 2 | Comparison of Digital Dissection and manual analyses of a lung adenocarcinoma section (GSM9226169).** **a,** Distributions of detected genes, mitochondrial read percentage and UMI counts per spot in Digital Dissection (Tool) and the manual workflow (Manual). Boxes indicate the median and interquartile range. **b,** UMAP representations of the nine clusters obtained by Louvain clustering. **c,** Spatial distribution of the corresponding cluster assignments. **d,** Proteinarium dendrograms generated from the cluster-level gene sets in each workflow. **e,** Protein interaction network for Cluster 1 in the tool and manual workflows. Yellow nodes denote the input group; red nodes in the manual network denote proteins introduced by network construction (*imputed* in the legend). **f,** First ten rows of the drug-repurposing annotation table displayed by Digital Dissection, showing retrieved compound information for LYZ and IL6. The annotations do not establish therapeutic efficacy.

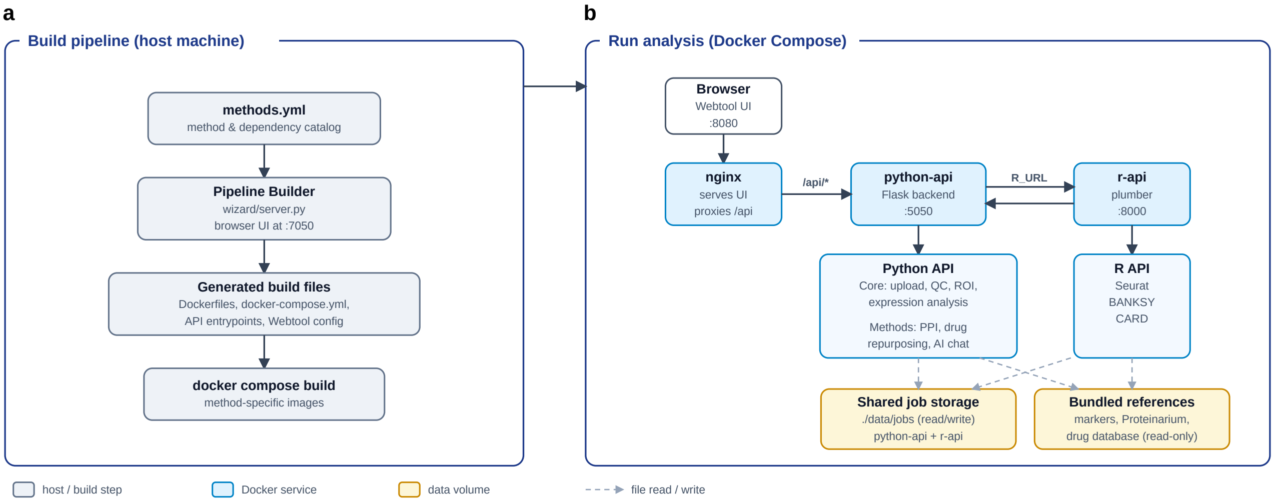



**Supplementary Figure 3 | System architecture of Digital Dissection.** **a,** Build pipeline. The Pipeline Builder reads the method and dependency catalog (`methods.yml`) and generates Dockerfiles, Docker Compose configurations and application programming interface (API) entry points for building method specific Docker images. **b,** Analysis runtime. The browser interface is served by nginx, which routes requests to the Flask based Python API. The Python API handles data upload, quality control, region of interest selection, expression analysis, protein–protein interaction (PPI) network analysis, drug repurposing lookup and optional AI interpretation, while communicating with the R API through plumber for Seurat, BANKSY and CARD analyses. Both services access shared job storage and bundled reference resources.

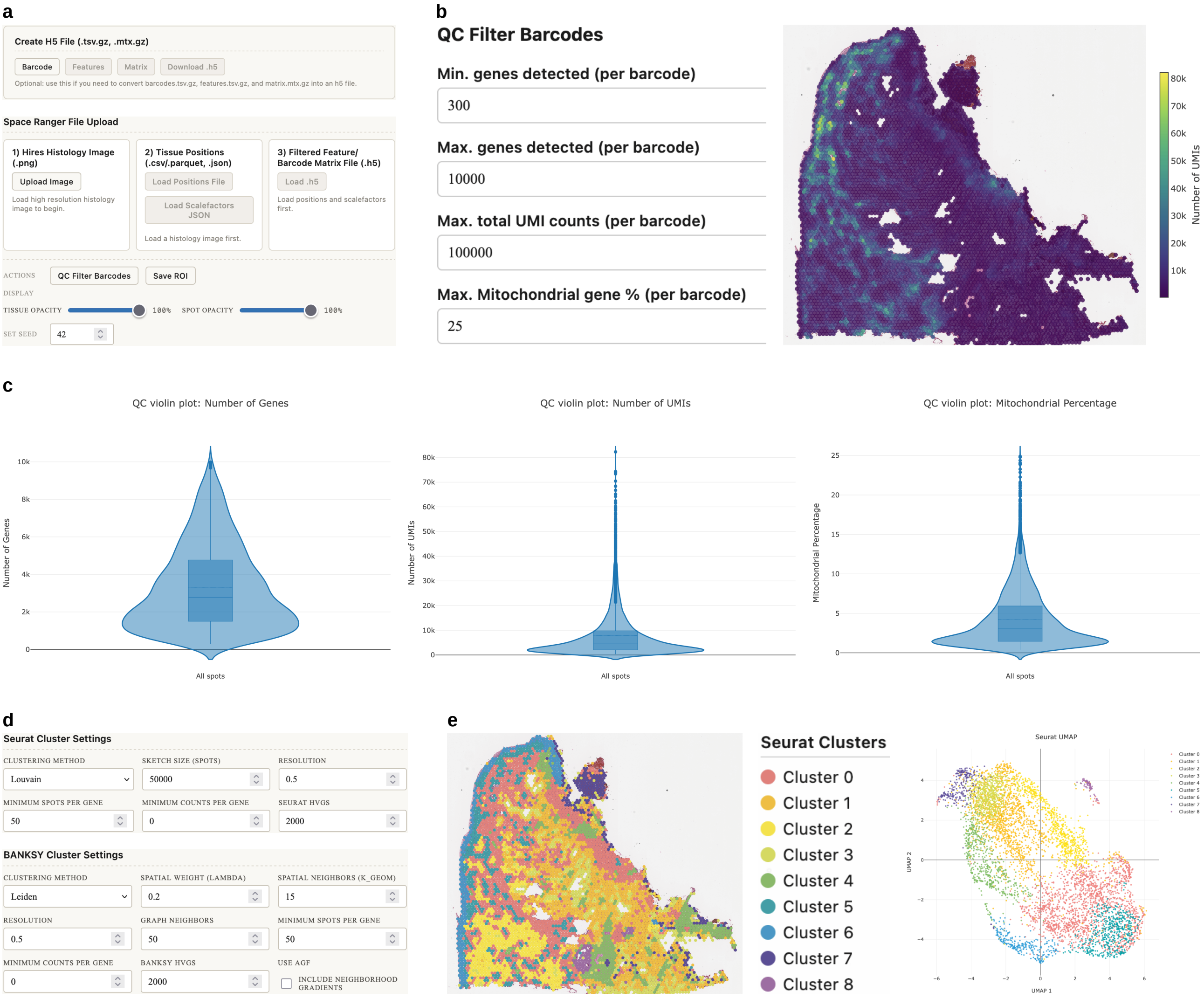


**Supplementary Figure 4 | Data input, quality control and clustering in Digital Dissection.** **a,** Upload of Space Ranger output files and optional conversion of count matrices to HDF5 format. **b,** Quality control (QC) filtering parameters and spatial distribution of unique molecular identifier (UMI) counts per spot. **c,** Violin plots showing the distributions of detected genes, UMI counts and mitochondrial read percentages per spot. **d,** Seurat and BANKSY clustering parameters. **e,** Spatial distribution and uniform manifold approximation and projection (UMAP) representation of clusters obtained using Seurat.

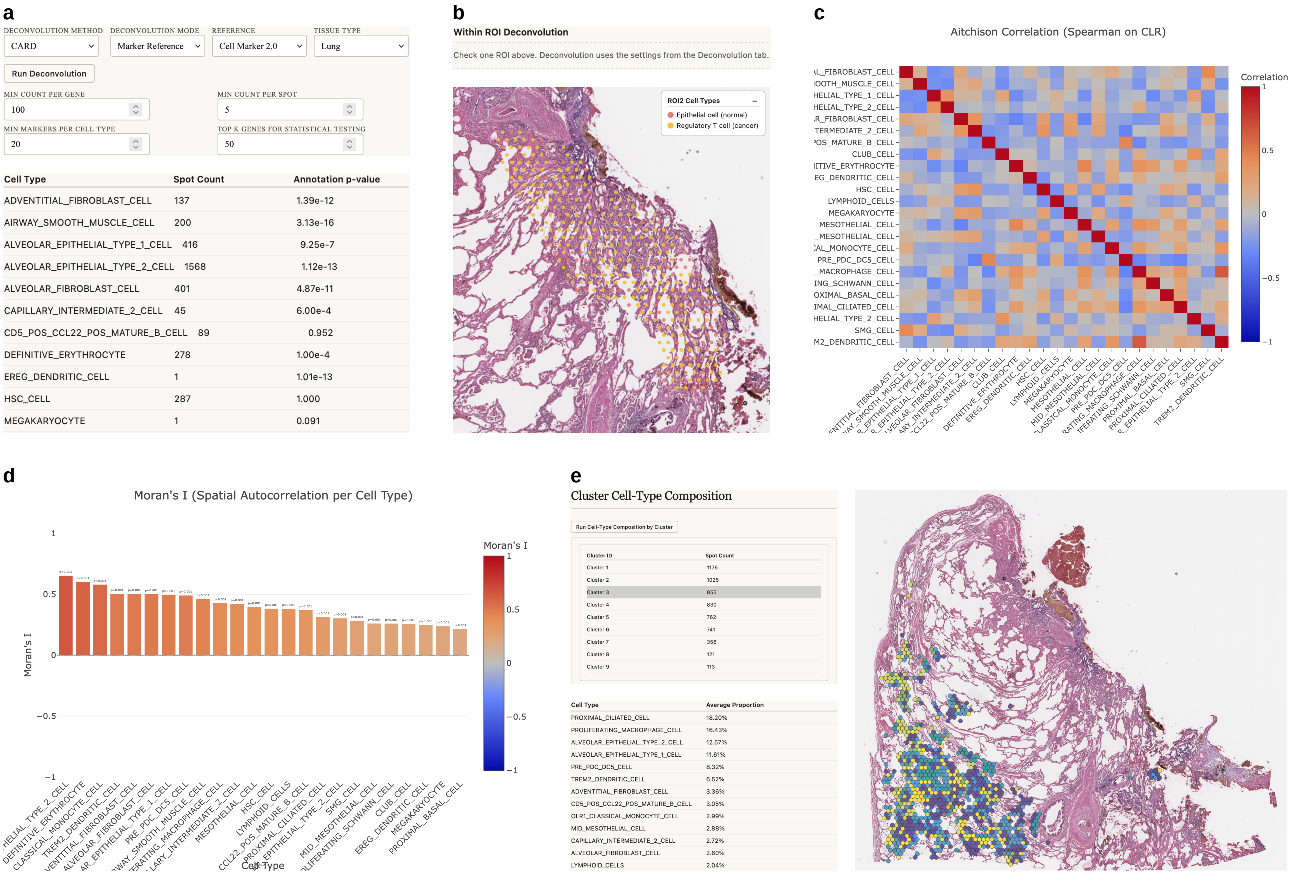



| Cell Type | Spot Count | Annotation p-value |
| --- | --- | --- |
| ADVENTITIAL_FIBROBLAST_CELL | 137 | 1.39e-12 |
| AIRWAY_SMOOTH_MUSCLE_CELL | 200 | 3.13e-16 |
| ALVEOLAR_EPITHELIAL_TYPE_1_CELL | 416 | 9.25e-7 |
| ALVEOLAR_EPITHELIAL_TYPE_2_CELL | 1568 | 1.12e-13 |
| ALVEOLAR_FIBROBLAST_CELL | 401 | 4.87e-11 |
| CAPILLARY_INTERMEDIATE_2_CELL | 45 | 6.00e-4 |
| CD5_POS_CCL22_POS_MATURE_B_CELL | 89 | 0.952 |
| DEFINITIVE_ERYTHROCYTE | 278 | 1.00e-4 |
| EREG_DENDRITIC_CELL | 1 | 1.01e-13 |
| HSC_CELL | 287 | 1.000 |
| MEGAKARYOCYTE | 1 | 0.091 |



| Cluster ID | Spot Count |
| --- | --- |
| Cluster 1 | 1176 |
| Cluster 2 | 1025 |
| Cluster 3 | 855 |
| Cluster 4 | 830 |
| Cluster 5 | 762 |
| Cluster 6 | 741 |
| Cluster 7 | 356 |
| Cluster 8 | 121 |
| Cluster 9 | 113 |

| Cell Type | Average Proportion |
| --- | --- |
| PROXIMAL_CILIATED_CELL | 18.20% |
| PROLIFERATING_MACROPHAGE_CELL | 16.43% |
| ALVEOLAR_EPITHELIAL_TYPE_2_CELL | 12.57% |
| ALVEOLAR_EPITHELIAL_TYPE_1_CELL | 11.61% |
| PRE_PDC_DC5_CELL | 8.32% |
| TREM2_DENDRITIC_CELL | 6.52% |
| ADVENTITIAL_FIBROBLAST_CELL | 3.36% |
| CD5_POS_CCL22_POS_MATURE_B_CELL | 3.05% |
| OLR1_CLASSICAL_MONOCYTE_CELL | 2.99% |
| MID_MESOTHELIAL_CELL | 2.88% |
| CAPILLARY_INTERMEDIATE_2_CELL | 2.72% |
| ALVEOLAR_FIBROBLAST_CELL | 2.60% |
| LYMPHOID_CELLS | 2.04% |

**Supplementary Figure 5 | Cell type deconvolution in Digital Dissection.** **a,** CARD deconvolution settings using a marker gene reference and the resulting cell type annotation table. **b,** Spatial distribution of inferred cell types within ROI 2. **c,** Correlation matrix of estimated cell type proportions, calculated using Spearman correlation following centered log ratio transformation (Aitchison correlation). **d,** Spatial autocorrelation of estimated cell type proportions, measured using Moran's I. **e,** Cell type estimates for a selected cluster, showing average proportions and their spatial distribution within the tissue section.

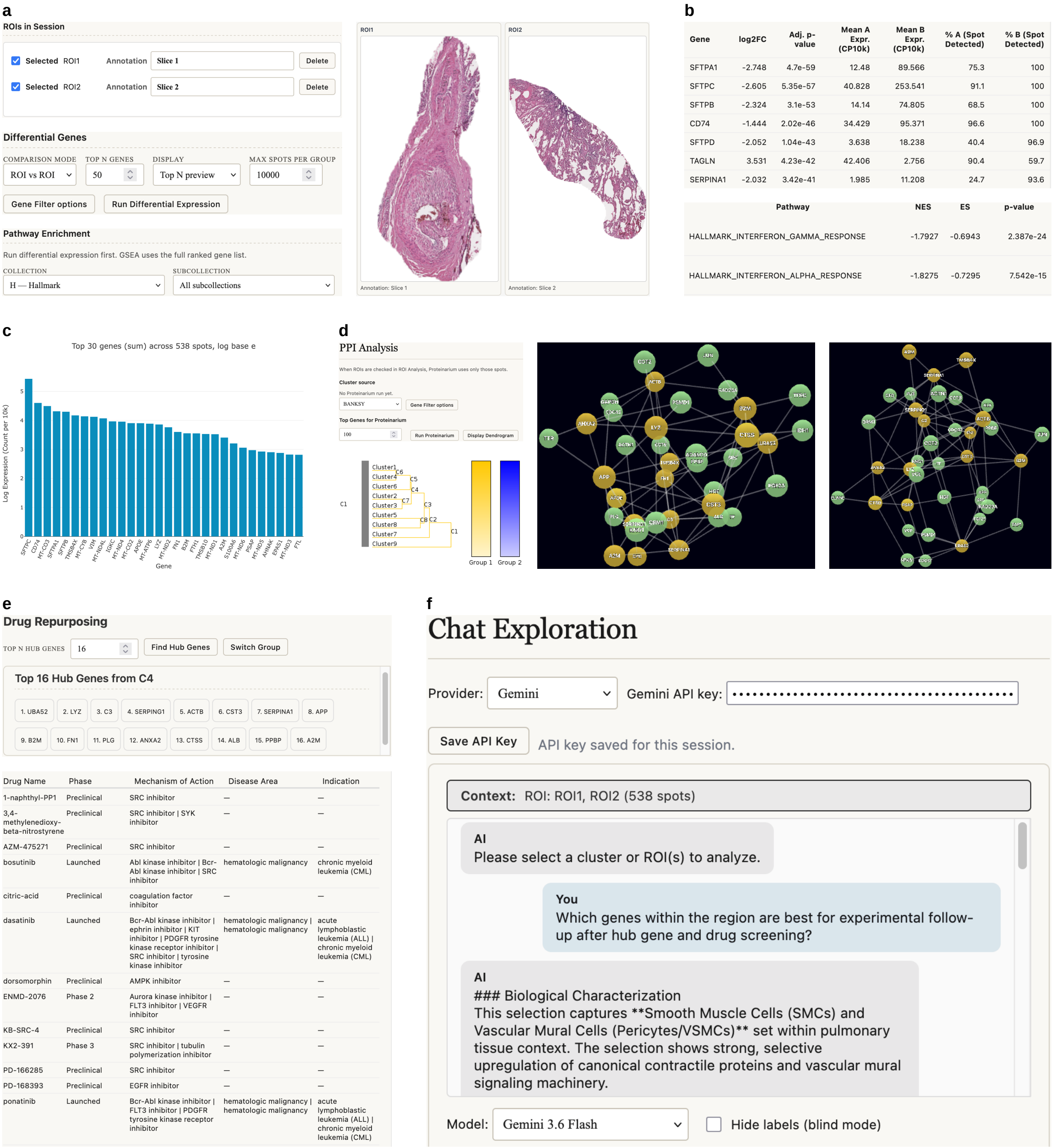



| Gene | log2FC | Adj. p-value | Mean A Expr. (CP10k) | Mean B Expr. (CP10k) | % A (Spot Detected) | % B (Spot Detected) |
| --- | --- | --- | --- | --- | --- | --- |
| SFTPA1 | -2.748 | 4.7e-59 | 12.48 | 89.566 | 75.3 | 100 |
| SFTPC | -2.605 | 5.35e-57 | 40.828 | 253.541 | 91.1 | 100 |
| SFTPB | -2.324 | 3.1e-53 | 14.14 | 74.805 | 68.5 | 100 |
| CD74 | -1.444 | 2.02e-46 | 34.429 | 95.371 | 96.6 | 100 |
| SFTPD | -2.052 | 1.04e-43 | 3.638 | 18.238 | 40.4 | 96.9 |
| TAGLN | 3.531 | 4.23e-42 | 42.406 | 2.756 | 90.4 | 59.7 |
| SERPINA1 | -2.032 | 3.42e-41 | 1.985 | 11.208 | 24.7 | 93.6 |

| Pathway | NES | ES | p-value |
| --- | --- | --- | --- |
| HALLMARK_INTERFERON_GAMMA_RESPONSE | -1.7927 | -0.6943 | 2.387e-24 |
| HALLMARK_INTERFERON_ALPHA_RESPONSE | -1.8275 | -0.7295 | 7.542e-15 |



| Drug Name | Phase | Mechanism of Action | Disease Area | Indication |
| --- | --- | --- | --- | --- |
| 1-naphthyl-PP1 | Preclinical | SRC inhibitor | — | — |
| 3,4-methylenedioxy-beta-nitrostyrene | Preclinical | SRC inhibitor \| SYK inhibitor | — | — |
| AZM-475271 | Preclinical | SRC inhibitor | — | — |
| bosutinib | Launched | Abl kinase inhibitor \| Bcr-Abl kinase inhibitor \| SRC inhibitor | hematologic malignancy | chronic myeloid leukemia (CML) |
| citric-acid | Preclinical | coagulation factor inhibitor | — | — |
| dasatinib | Launched | Bcr-Abl kinase inhibitor \| ephrin inhibitor \| KIT inhibitor \| PDGFR tyrosine kinase receptor inhibitor \| SRC inhibitor \| tyrosine kinase inhibitor | hematologic malignancy \| hematologic malignancy | acute lymphoblastic leukemia (ALL) \| chronic myeloid leukemia (CML) |
| dorsomorphin | Preclinical | AMPK inhibitor | — | — |
| ENMD-2076 | Phase 2 | Aurora kinase inhibitor \| FLT3 inhibitor \| VEGFR inhibitor | — | — |
| KB-SRC-4 | Preclinical | SRC inhibitor | — | — |
| KX2-391 | Phase 3 | SRC inhibitor \| tubulin polymerization inhibitor | — | — |
| PD-166285 | Preclinical | SRC inhibitor | — | — |
| PD-168393 | Preclinical | EGFR inhibitor | — | — |
| ponatinib | Launched | Bcr-Abl kinase inhibitor \| FLT3 inhibitor \| PDGFR tyrosine kinase receptor inhibitor | hematologic malignancy \| hematologic malignancy | acute lymphoblastic leukemia (ALL) \| chronic myeloid leukemia (CML) |



**Supplementary Figure 6 | Region of interest analysis, protein interaction networks, drug repurposing and AI interpretation.** **a,** Two freehand regions of interest (ROIs) selected on the tissue image, with controls for differential expression and pathway enrichment analysis. **b,** Differential expression results between the ROIs and enrichment results for MSigDB Hallmark gene sets. **c,** Summed normalized expression of the 30 most highly expressed genes across both ROIs (natural log scale). **d,** Proteinarium analysis settings, dendrogram and protein–protein interaction (PPI) network visualizations. **e,** Hub proteins identified for dendrogram group C4 and corresponding drug repurposing results. **f,** AI chat interface showing Gemini's interpretation of the selected ROIs.

### Supplementary Note 1. Computational benchmarking

Docker build performance was measured on five computers (S1–S5). For each selected method configuration, the R-API and Python-API Docker images were built concurrently with caching disabled. Build times were measured for each service and for the overall build. The total elapsed time therefore need not equal the sum of the two service times. Recorded build times and Docker image sizes are provided in Supplementary Tables 3–5.

#### Computational environments

| System | Architecture | Docker Engine | Docker Compose |
| --- | --- | --- | --- |
| S1 | arm64 | 28.5.1 | v2.40.0-desktop.1 |
| S2 | x86_64 | 29.6.1 | v5.1.4 |
| S3 | arm64 | 29.3.1 | v5.1.1 |
| S4 | arm64 | 29.4.0 | v5.1.2 |
| S5 | arm64 | 29.4.1 | v5.1.3 |

### Supplementary Note 2. Interface runtime measurements

Execution times were recorded through the interface for two 10x Genomics Visium HD colorectal sections. Timing began with the user action and ended at the completion endpoint listed below. Dataset D1 was analyzed on system S1 and contained 76,736 spots after quality-control filtering. Dataset D2 was analyzed on system S3 and contained 18,085 genes and 545,913 loaded spots, of which 187,617 were retained after quality control (8-$\mu$m binning). Recorded execution times are in Supplementary Table 6, and analysis parameters are in Supplementary Table 7.

#### Timed interface operations

| **Operation** | **Interface action** | **Completion endpoint** |
| --- | --- | --- |
| Create HDF5 file | Load barcode, feature and matrix files | HDF5 file download completed |
| Load expression data | Upload image, positions CSV, scale-factor JSON and HDF5 file | Data reported as loaded and the tissue/spot overlay rendered |
| Quality-control filtering | Apply barcode filter | Filtering completed and tissue/spot overlay updated |
| Seurat clustering | Run clustering | Clusters displayed |
| BANKSY clustering | Run BANKSY clustering | Clusters displayed |
| Region-of-interest expression plot | Generate bar chart | Bar chart generated |
| Heatmap (all clusters) | Generate heatmap | Heatmap generated |
| Gene lookup | Search one gene symbol | Result table and visualization controls populated |
| Differential expression | Run cluster-versus-cluster differential expression | Differential-expression results table populated |
| Dendrogram creation | Run Proteinarium | Dendrogram displayed |
| Protein interaction network (one graph) | Generate graph for one Proteinarium group | Interactive graph rendered |
| Protein interaction network (two graphs) | Generate graphs for two Proteinarium groups | Interactive graphs rendered |
| Hub-gene identification | Find hub genes | Hub-gene list populated |
| CARD deconvolution (marker reference) | Run deconvolution for the selected tissue type | Cell-type assignments and counts returned |

D1 and D2 were analyzed on different computers, and some BANKSY settings differed between the two analyses. These measurements are descriptive and should not be interpreted as a controlled assessment of scaling with dataset size. The first BANKSY run for D2 failed; the reported duration is for the successful second attempt.
